# Colonic mucus architecture and particle-specific interactions shape the transport of viruses and bacterial extracellular vesicles

**DOI:** 10.64898/2026.11.30.770358

**Authors:** Sandra L. Arias, Adarsh Singh, Ellen W. van Wijngaarden, Qiaojuan Shi, Warren Zipfel, Meredith N. Silberstein, Ilana L. Brito

**Affiliations:** Meinig School of Biomedical Engineering, Cornell University, Ithaca, NY, USA; Mechanical and Aerospace Engineering, Cornell University, Ithaca, NY, USA; Engineered Living Materials Institute, Cornell University, Ithaca, NY, USA

**Keywords:** host-microbiome interactions, bacterial extracellular vesicles, anomalous diffusion, hopping dynamics, SARS-CoV-2, single particle tracking

## Abstract

Colonic mucus has long been thought to exist as two layers, a firm inner stratum beneath a loose outer layer. However, using high-resolution, depth-resolved particle tracking on fresh murine intestinal tissue, we show that at the nanoscale, colonic mucus is a continuous hydrogel in which slower- and faster-moving particles coexist at every depth rather than segregating into layers. In the ileum, particles moved faster than in the colon and more consistently across animals, whereas in the colon, permeability varied primarily between animals rather than with depth. To isolate the biophysical principles governing barrier selectivity in human mucus, we utilized human cell-derived mucus (HCDM), which reproduces the mode of transport of native murine mucus at higher mobility. We find that viruses and bacterial extracellular vesicles (bEVs) exhibit a broad spectrum of transport behaviors that extend beyond strict physical dimensions. While some bEVs navigate with minimal resistance, others undergo transient caging consistent with weak, non-specific interactions. At the extreme, specific particles face high-affinity chemical traps, as suggested by the spike dependence of SARS-CoV-2 trapping. Ultimately, our findings complement the classical view of colonic mucus as a continuous, heterogeneous gel, within which particle-specific interactions shape the fate of viruses and bEVs. This framework suggests that host-microbiome communication depends not only on the molecular identity of the cargo but also on the mechanisms that regulate its transport through mucus.

**SIGNIFICANCE:** Mucus is the primary barrier at epithelial surfaces, yet the physical principles determining how it selectively regulates the transport of biologically relevant particles remain incompletely understood. We complement the classical ‘two-layer’ model of colonic mucus by showing that, at the nanoscale, it is a continuous, patchy gel in which slower- and faster-moving particles coexist at every depth. Using a colonic human mucus mimic, we find that particle surface chemistry is a key determinant of viral and bEV transport through mucus. By defining nanoscale heterogeneity of mucus and the physical rules governing nanoparticle transport, this work provides a mechanistic framework for understanding how pathogen- and commensal-derived cargo accesses the epithelium.

## INTRODUCTION

The gastrointestinal mucosal barrier is the body’s first line of defense, yet while resisting trillions of microbes from the epithelium, it must simultaneously allow the rapid diffusion of nutrients and signaling molecules^1^. This selective permeability is not a passive property of a static gel but a dynamic transport problem. Although the porosity of mucus generally permits the diffusion of small molecules and thwarts whole bacteria, of particular interest is what determines the fate of sub-micron-scale structures, such as viruses and bacterial extracellular vesicles (bEVs), which interact with the mucus network on spatial scales intermediate between these extremes.

The prevailing view of colonic mucus is that of a stratified structure, composed of a dense, adherent inner hydrogel layer that is largely devoid of bacteria, situated beneath a loose outer layer^2,3^. This has provided an important basis for understanding the organization of the colonic mucus barrier. It was established through measurements of mucus thickness, aspiration of the superficial mucus layer, and the localization of bacteria and bacteria-sized microspheres^2–5^. Whether this framework also describes the transport landscape experienced by nanoscale biological particles is unclear. Viruses and bEVs are roughly an order of magnitude smaller than the bacteria that originally defined the model, and they move through mucus via passive transport rather than active mobility, e.g., using flagellar motion. Consequently, they interrogate the mucus network over fundamentally different spatial and temporal scales. Although numerous studies have characterized nanoparticle transport through mucus^6–8^, these measurements have rarely been considered in the context of the spatial organization of the native colonic barrier. Thus, how nanoscale particles navigate the spatial heterogeneity of native mucus, and how this transport relates to the established two-layer organization, remain open questions.

Classical models treat mucus as a simple steric filter, where transport is largely predicted by the ratio of particle size to mesh spacing^9^, but evidence from multiple mucosal systems challenges this view. Surface chemistry (e.g., charge^10^, hydrophobicity^11^, and specific binding^12^) emerges as a primary determinant of particle fate, often independent of size. Transport in biopolymer networks like mucus is also inherently heterogeneous and anomalous^13^, with particle mobility varying substantially as a function of local microstructure^14^. Empirical data support this framework: charge-neutral stealth nanoparticles can penetrate mucus faster than smaller counterparts^15^, and influenza virus exploits transient, sialic acid–mediated interactions in mucins to avoid irreversible trapping and maintain mobility^12^, demonstrating that surface chemistry shapes mucosal fate as powerfully as particle size.

Critically, however, this mechanistic framework has been built almost exclusively on synthetic nanoparticles with well-defined, tunable surfaces. The biologically relevant particles that navigate the mucosal barrier *in vivo*, including viruses and bEVs, possess complex and heterogeneous surface compositions^16^, which are difficult to recapitulate with simplified synthetic systems. Consequently, it remains unclear whether transport principles established for synthetic nanoparticles extend to these biological structures. Until we can mechanistically decouple transient physical caging from specific adhesive interactions for biologically realistic particles, we lack the predictive framework required to understand how cargo from diverse pathogens and commensals interacts with this barrier.

In this study, we investigate the physical constraints and particle–mucus interactions that control nanoparticle transport by combining functional mapping of native tissue with high-resolution mechanistic analysis. First, to isolate the intrinsic structural and transport properties of the mucus network, we performed depth-resolved single-particle tracking (SPT) in freshly collected, intact murine colonic mucus. By localizing individual nanoparticles with nanometer-scale precision, SPT enables direct measurement of local transport behavior and, through spatial variations in particle mobility, mapping of structural heterogeneity at scales inaccessible to conventional imaging or bulk rheological measurements. Using polyethylene glycol-coated (PEGylated) nanoparticles as minimally adhesive microrheological probes, we generated a continuous mobility profile to map the barrier’s spatial organization. Second, we leveraged a validated human cell-derived mucus (HCDM) platform, which produces a mixture of MUC2 and MUC5AC and mimics the rheological properties of human colonic mucus biopsies^11,17^, to analyze the diffusion of a diverse panel of biological nanoparticles, including clinically relevant gastroenteritis agents (astrovirus, norovirus, rotavirus), SARS-CoV-2, and 12 distinct populations of gut bacterial bEVs spanning four major phyla.

Our findings complement the classical two-layer model by showing that at the 100 nm scale, colonic mucus functions as a heterogenous hydrogel in which slow- and fast-moving particle populations coexist at every depth rather than segregating into discrete layers. We also find that mobility of biological nanoparticles in HCDM is not predicted by diameter or particle type and instead reflects particle-specific interactions, with some experiencing weak steric confinement while others undergo prolonged adhesive trapping. In SARS-CoV-2, removal of the spike protein increased mobility about four-fold, and competitive inhibition with free sialic acid increased it in a dose-dependent manner, providing evidence that specific particle surface components can influence mucus interactions. Together, these results provide a revised framework for understanding colonic mucus as a transport barrier, suggesting how heterogeneity in particle mobility and surface-mediated interactions together shape nanoscale transport at the host-microbiome interface.

## RESULTS

### Colonic mucus is heterogeneous not depth-stratified

To determine if the intestinal barrier functions as a stratified filter, we performed high-resolution, depth-resolved tracking of PEGylated nanoparticles in fresh colon explants from 5 mice. Initial probing with 200 nm particles showed they were almost entirely excluded from the bulk gel, whereas 100 nm particles successfully penetrated the mucus to allow for detailed mapping. Using the 100 nm particles, we analyzed 1–3 z-stacks per animal, spanning up to 130 µm in optically accessible depth from the luminal surface toward the epithelium (**Figure 1A**). This range spans the predicted boundary region in the classic two-layer model, which consists of a loose, ~100 µm outer layer resting upon a firm ~50 µm inner layer^5^.

**Figure 1.**
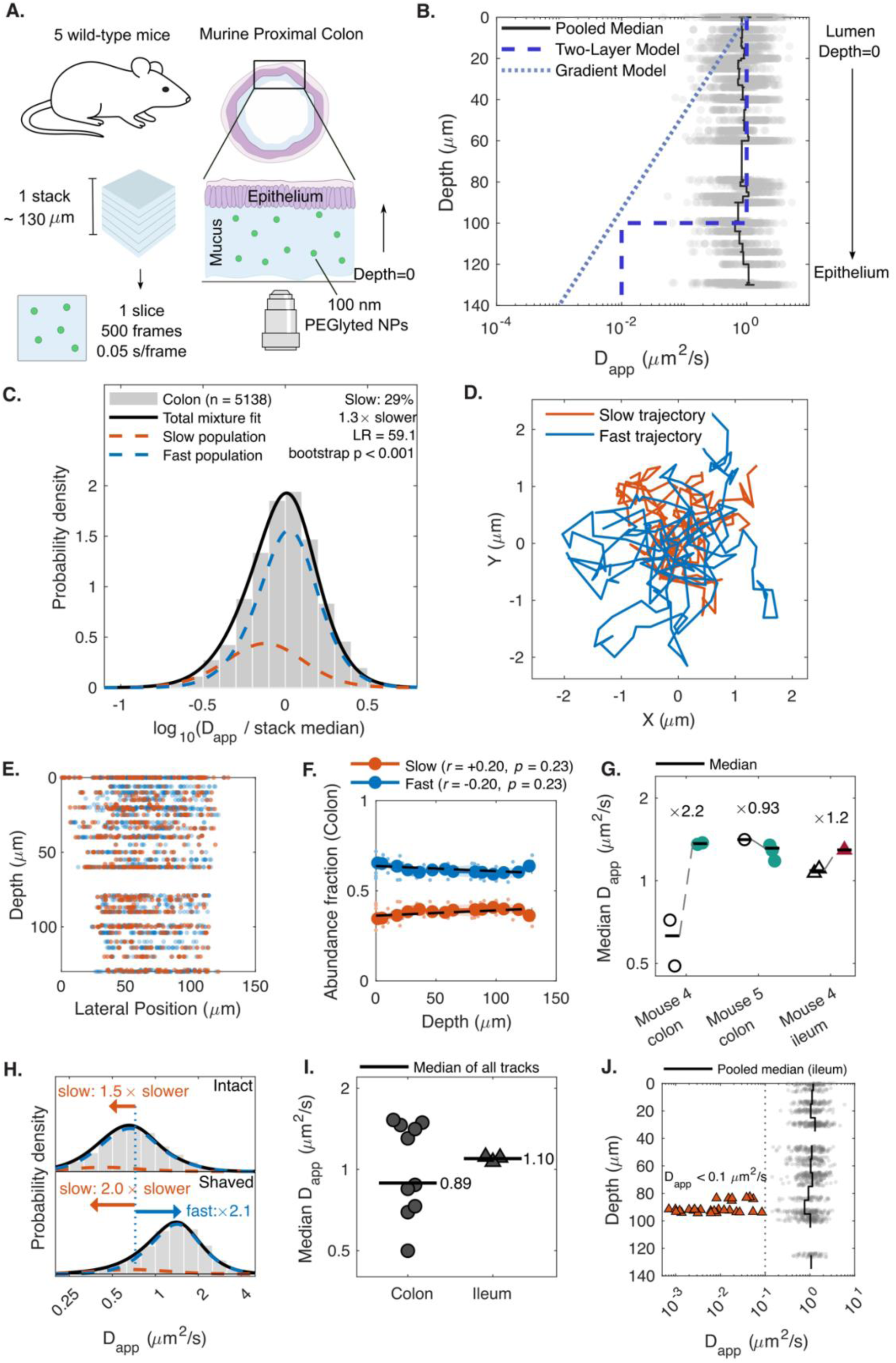
Colonic mucus is not depth-stratified but heterogeneous in particle mobility. **(A)** Workflow for assessing the transport properties of PEGylated nanoparticles in freshly isolated murine intestinal mucus. **(B)** Depth-resolved apparent diffusion coefficient (D_app_). Grey dots are individual trajectories, and the black line is the pooled median in 10 µm depth bins. Depth 0 corresponds to mucus at the luminal surface, with increasing depth (> 50 µm) extending toward the epithelium. Theoretical trend lines for a two-layer stratified model (inner and outer layers of ~50 and ~100 µm, respectively) and a linear gradient model are shown for comparison. **(C)** Gaussian Mixture Modeling (GMM) decomposition of the distribution of log10 D_app_ (centered on each stack) in murine colonic mucus, showing the identification of distinct subpopulations. The fit accounts for the estimation noise expected at each track length. Dashed curves are the slow (orange) and fast (blue) components and the black curve is their sum. The slow population holds 29% of trajectories and is 1.3-fold slower (likelihood ratio 59.1, parametric bootstrap p < 0.001). **(D)** Representative trajectories corresponding to the slow-moving (orange) and fast-moving (blue) particles identified in (C). **(E)** Lateral spatial reconstruction (X-Z plane) generated from independently acquired z-stack imaging planes spanning the mucus thickness. Each dot represents the centroid of a single particle trajectory positioned according to its depth relative to the luminal surface (0 μm) and color-coded by its GMM classification (orange: slow-moving trajectories; blue: fast-moving trajectories). **(F)** Depth-dependent relative population abundance in colonic mucus (from the model in which the slow weight depends on track length; its mean, 37%, differs from the 29% in (C), which is the single weight fitted without that dependence). Shaded regions indicate the 95% confidence interval. Each curve is the mean of the images (stack × depth) in 20 µm windows and small dots are single images. Dashed lines indicate within-stack linear trends; r is the within-stack correlation with depth, averaged over animals, and p is the permutation p-value. **(G)** Median D_app_ in intact (open symbols) and shaved (filled symbols) mucus for each animal imaged in both states (colon, mice 4 and 5; ileum, mouse 4). Symbols are stack medians, bars are medians of all trajectories, and numbers give the fold change after shaving. **(H)** D_app_ distributions in intact (top; 2,091 tracks, 3 stacks) and shaved (bottom; 2,820 tracks, 5 stacks) colon from the same two animals (mice 4 and 5). Orange arrows indicate the fold difference between component centers (1.5-fold in intact and 2.05-fold in shaved colon). The blue arrow indicates the ~2-fold shift in the fast component after shaving (pooled across animals). **(I)** Median D_app_ of each stack (markers) in colonic (10 stacks, 5 animals) and ileal (3 stacks, 2 animals) mucus. Black bars are the medians of all trajectories (0.89 and 1.10 µm^2^/s). **(J)** D_app_ of individual trajectories in ileal mucus against depth (1,424 trajectories). The black line is the pooled median in 10 µm bins and orange triangles are very slow trajectories (D_app_ < 0.1 µm^2^/s), found in deep images of one stack.

From these trajectories (n=5,138), we extracted the apparent diffusion coefficient (D_app_), calculated from each track’s mean squared displacement (MSD) at a lag of 0.25 s corrected for localization error and exposure blur, and the anomalous exponent (α), estimated from the ensemble MSD. D_app_ quantifies particle mobility, whereas α characterizes the mode of motion. Our data do not support either a two-layer stratified model (which would present as a sharp, stepwise drop in mobility at a discrete boundary) or a linear gradient (which would manifest as a steady, progressive decline with depth) for 100 nm penetrating particles (**Figure 1B**). Across imaging stacks, D_app_ showed no consistent trend with depth (overall median D_app_ = 0.89 μm^2^/s, median within-stack change about −3% per 100 µm). Likewise, there was no detectable relationship between depth and α (ensemble α=0.96, Spearman ρ = +0.41, p = 0.15). Instead, variance partitioning of D_app_ showed substantial variation between animals (SD = 0.15, 95% CI 0.08–0.29).

To determine whether particle transport reflected multiple underlying microenvironments, we fitted mixture models to the distribution of D_app_, centered on each stack and accounting for the estimation noise expected at each track length. With the noise modelled, two populations (slow and fast-moving particles) described the data better than one (likelihood ratio 59.1; maximum 33.7 under a parametric bootstrap of the one-population model, p < 0.001). The slow-moving population was about 1.3-fold slower than the fast-moving population and held 29 % of trajectories (**Figure 1 C, D**). A third component did not improve the fit (likelihood ratio 3.6). Slow- and fast-moving particles were found throughout the entire mucus thickness (**Figure 1E**), indicating that they are not segregated into discrete strata. The proportion of slow-moving particles did not change significantly with depth (image-level r = +0.20, permutation p = 0.23) (**Figure 1F**).

Because murine colonic mucus can reach 200 µm thick^4^, the initial imaging depth may not have fully captured the deepest adherent mucus regions. To directly interrogate these deeper regions, we gently shaved off the loose superficial mucus from two animals. Removing the superficial mucus increased mobility in mouse 4 (median 0.64 to 1.42 µm^2^/s) but changed little in mouse 5 (1.41 to 1.32 µm^2^/s; **Figure 1G**). Pooled across the two animals, this increase was mainly in the fast population. The slow population persisted (11% of tracks; bootstrap p < 0.001) and was more clearly separated from the fast one (2.05-fold slower, versus 1.5-fold in intact colon of the same animals) (**Figure 1H**). These findings suggest that the two populations may reflect coexisting environments within the mucus rather than a distinct stratum or a gradient from its surface.

To compare these properties in the ileum, we analyzed ileal mucus from two of the same mice (n=1,424 tracks). In both animals, the ileum was 1.4- and 1.7-fold more permeable than the colon (median D_app_ 1.10 versus 0.89 µm^2^/s) (**Figure 1I**). As in the colon, a slower population was also detected (about 1.7-fold slower, 28% of trajectories), after excluding a very slow tail. This tail comprised a small group of very slow particles (2.0% of trajectories with D_app_ below 0.1 µm^2^/s, versus 0.1% in the colon), found in deep planes (**Figure 1J, Supplementary Figure 1**). In mouse 4, shaving the ileum increased D_app_ only modestly (1.09 to 1.35 µm^2^/s) (**Figure 1G**). Overall, the colon and ileum showed similar near-Brownian particle transport (ensemble α = 0.96 in both) but differed in how mobility varied: the ileum showed more consistent particle mobility across stacks and animals (SD of animal medians 0.004 vs. 0.17 in colon), with rare, slow-moving particles detected in deep planes, whereas the colon showed greater variation in mobility between animals.

Ultimately, these findings complement the classical two-layer model. At the 100 nm scale, murine colonic mucus supports a range of particle mobilities rather than distinct depth-dependent layers. Slow- and fast-moving particle populations coexist throughout the mucus thickness, consistent with the heterogeneity observed in biopolymer hydrogels^14^. This heterogeneity may reflect local differences in mucus density. The abundance of slow-moving particles did not change significantly with depth, and differences between animals exceeded any depth-associated variation.

### Human cell-derived mucus shares the mode of particle motion of native intestinal mucus

To translate these findings to a human context and create a platform for high-throughput mechanistic studies, we evaluated the transport signatures of human cell-derived mucus (HCDM). Using the same 100 nm PEGylated tracers (n=1,047 tracks), we found uniform mobility across depth (plane-median D_app_ ranged from 2.4 to 2.8 μm^2^/s; Spearman ρ= −0.05, p = 0.90; **Figure 2A**). Overall, HCDM was about 2.4 to 2.9-fold more permeable than native mucus (median D_app_ 2.6 μm^2^/s compared to 0.89 in colon and 1.10 in ileum) (**Figure 2B**).

**Figure 2.**
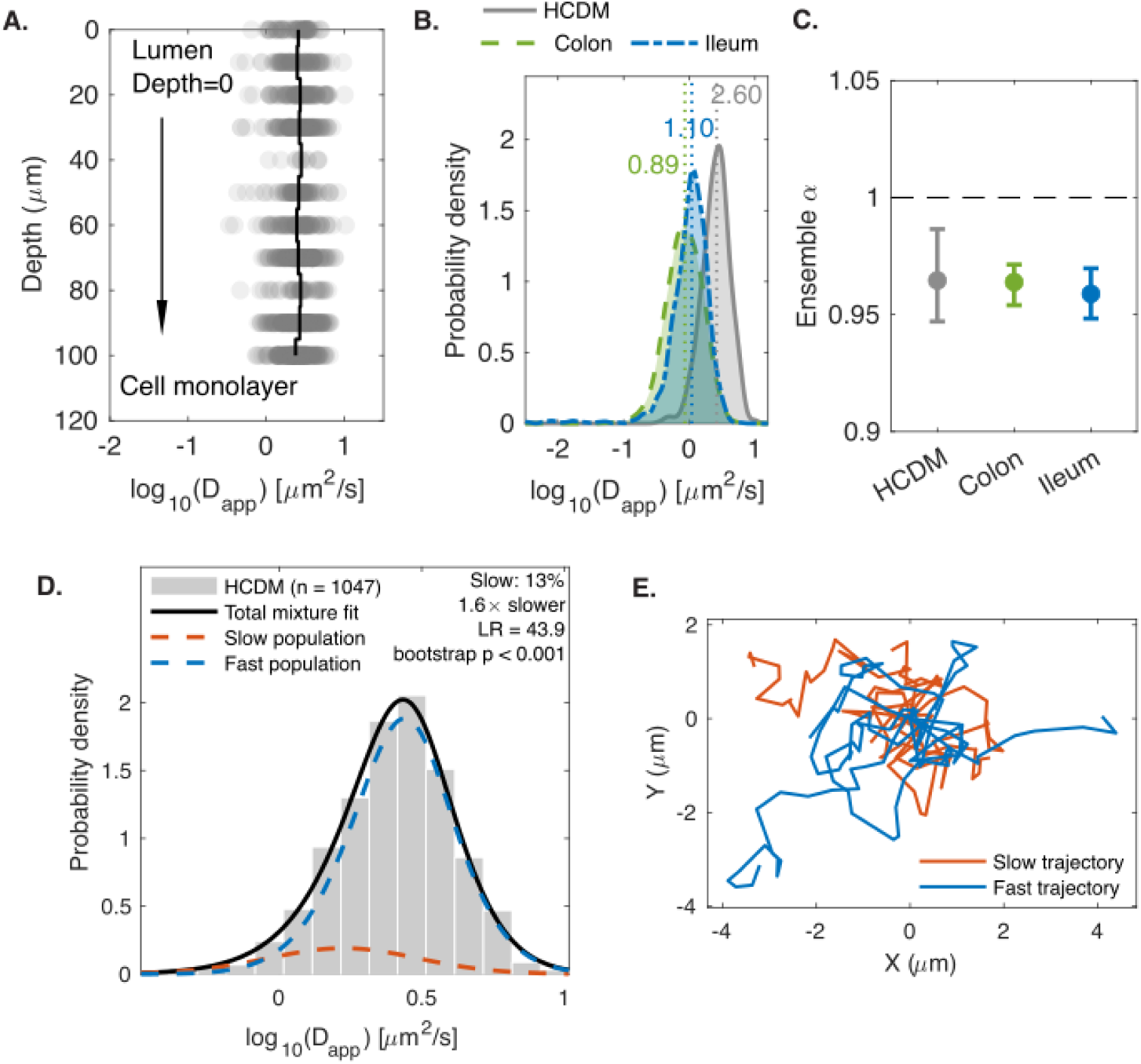
HCDM shares the mode of particle motion of native intestinal mucus. **(A)** Depth-resolved D_app_ for HCDM (one dot per trajectory; black line is the median of each imaging plane). Depth 0 corresponds to mucus at the luminal surface, with increasing depth extending toward the cell monolayer. Total trajectories (HCDM)= 1,047. **(B)** Kernel density estimates of log10 D_app_ for HCDM (grey), murine colonic mucus (green), and murine ileal mucus (blue). **(C)** Ensemble α for HCDM, and murine colonic and ileal mucus. **(D)** Two-component mixture model of per-trajectory log10 D_app_ in HCDM, accounting for the estimation noise expected at each track length, showing two mobility subpopulations (slow-moving, orange; fast-moving, blue). Likelihood ratio (two vs. one population) = 43.9; maximum 22.7 under a parametric bootstrap of the one-population model, p < 0.001. **(E)** Representative trajectories corresponding to the slow-moving (orange) and fast-moving (blue) particles defined in (D).

Despite these differences in speed, HCDM recapitulated near-Brownian, weakly sub-diffusive transport of native tissue. The ensemble α for HCDM (0.97) was indistinguishable, within confidence intervals, from that of colon and ileum mucus (0.96 in both), and as in native mucus, showed no trend with depth (Spearman ρ= +0.06, p = 0.89; **Figure 2C**). This suggests that particles encounter the same individual obstacles in both systems, though native mucus presents them more densely and continuously throughout the gel.

The mixture model likewise recovered two populations in HCDM (likelihood ratio 43.9, maximum 22.7 under a parametric bootstrap of the one-population model, p < 0.001), comprising interspersed slow- and fast-moving subpopulations analogous to those observed in murine mucus (**Figure 2D-E**). The slow-moving fraction was smaller in HCDM (13%), lower than in colon (29%) and ileum (28%), while its relative slowness was 1.6-fold slower versus 1.3-fold in colon and 1.7-fold in ileum. As in murine mucus, the spatial distribution of mobility subpopulations in HCDM remained uniform through the gel.

Together, these results indicate that HCDM reproduces several microscale transport signatures of native intestinal mucus, including comparable ensemble exponents and two mobility subpopulations, although particles move faster in HCDM and the slow-moving fraction is lower than in native mucus. This suggests that HCDM provides a tractable experimental system that captures the key aspects of the particle–gel interaction physics of the mucosal barrier within a simplified, macroscopically homogeneous framework.

### Surface interactions govern the transport of viruses and bEVs in mucus

To investigate how diverse biological particles navigate the mucus barrier, we utilized the HCDM platform to track a panel of four viruses and twelve bEVs. Analysis of individual trajectories (n = 11,174) revealed that particles exhibited highly conserved, weakly sub-diffusive motion (pooled α = 0.93, p < 0.001 versus α =1) (**Supplementary Figure 2, Supplementary Table 1**). Although mobility varied significantly between individual species, neither particle diameter (linear mixed-effects (LME) model, p = 0.12) nor particle type (virus vs. bEV, LME p = 0.51) significantly predicted mobility (**Figure 3A**). This decoupling suggests that transport in HCDM is not governed by steric size exclusion alone, but also by specific particle–mucus interactions.

**Figure 3.**
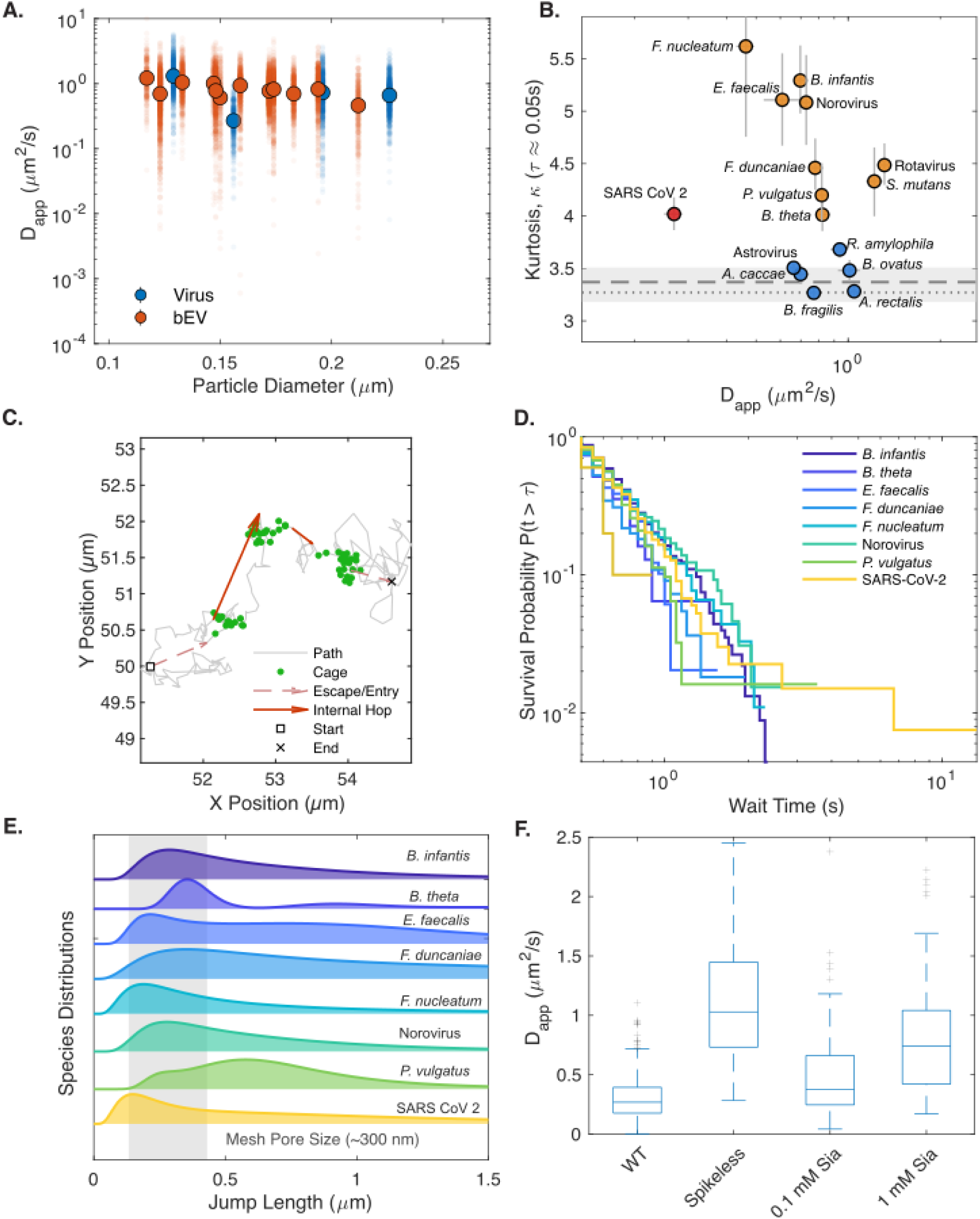
Surface interactions govern the transport of viruses and bEVs in mucus. **(A)** D_app_ (apparent diffusion coefficient at 0.25 s, log scale) plotted against the physical diameter of the respective particles. Large solid markers represent species-level medians with bootstrap 95% confidence intervals. The transparent background scatter clouds display the distribution of individual trajectory-level measurements for each species (n = 11,174 trajectories). **(B)** Deviation from simple diffusion, quantified by the trajectory kurtosis at a short lag time (τ=0.05s), plotted as a function of median D_app_. The horizontal dashed lines and shaded region denote the baseline for pure steric diffusion established by inert 100 nm PEGylated nanoparticles. Blue: Particles clustering near the PEG baseline. Orange: Transiently trapped particles that exhibit high initial κ but approach uniform motion at longer lag times (Δκ > 0.3). Red: Persistently trapped particles whose intermittent motion is sustained across lag times (Δκ < 0.3). Error bars represent 95% confidence intervals for both metrics. **(C)** Representative trajectory of *F. nucleatum* bEVs. The path (grey line) is segmented into localized caged states (green circles) and rapid hopping transitions (red arrows). **(D)** Survival probability distributions of cage waiting times for species exhibiting transient and persistent caging. **(E)** Ridgeline plot detailing the probability density of spatial jump lengths for species exhibiting transient and persistent caging. The vertical shaded region highlights peak jump lengths between 0.2 and 0.4 µm, with an approximate mesh pore size of ~ 300 nm. **(F)** D_app_ of wild-type (WT) SARS-CoV-2, spike-less SARS-CoV-2, and WT SARS-CoV-2 incubated with increasing concentrations of free sialic acid (Sia) (0.1 and 1 mM). Kruskal–Wallis p = 1.3 × 10^−72^, Bonferroni-adjusted p < 10^−4^ for all pairwise comparisons. Boxes show the median and interquartile range.

To resolve the nature of these interactions, we analyzed short-interval particle displacements (0.05 s) using kurtosis (κ) (degree of tailedness) to distinguish steady diffusion from intermittent trapping. High κ (>> 3) reflects a system where most particles are highly restricted (due to steric or biochemical entrapment), while a small fraction undergo occasional larger movements. Inert 100 nm PEGylated nanoparticles established a baseline for pure steric diffusion in HCDM (κ = 3.27 and 3.37 in high- and low-mobility domains, respectively). Relative to this baseline, biological particles exhibited a wide spectrum of behaviors (**Figure 3B**, **Table 1**). Six of the sixteen species clustered near the PEGylated baseline (κ ≈ 3–3.7), consistent with sterically dominated diffusion. The remaining species displayed elevated kurtosis (κ > 4), indicative of highly intermittent motion consistent with biochemical surface interactions. A subset, exemplified by *F. nucleatum* and *B. infantis* bEVs, exhibited markedly high kurtosis (κ > 5), reflecting pronounced trapping punctuated by rare, large displacements; however, this intermittency was attenuated at longer lag times (0.25 s), suggesting that their surface interactions are transient and thermally reversible (**Table 1**). By contrast, SARS-CoV-2 combined low overall mobility (median D_app_ = 0.27 µm^2^/s) with moderate κ and persistent intermittency, suggesting long-lived tethering to the mucus network (**Figure 3B, Supplementary Table 1**).

**Table 1:** Kinetic parameters and transport regimes of biological nanoparticles in human cell derived mucus (HCDM). Particles are organized by transport behavior, with species listed alphabetically within each category. Deviation from simple diffusion quantified by the trajectory kurtosis at a short lag time (τ = 0.05s), where κ=3 corresponds to uniform, random motion. Changes in motion over time are captured by kurtosis at a longer lag time (τ = 0.25s), reflecting the extent to which initially intermittent, heterogeneous motion becomes more uniform. The characteristic escape time (*τ_c_*) represents the average duration for transient caging beyond the tail cutoff for species whose waiting times were exponential or indistinguishable from exponential (ΔAIC < 2 in favor of a power law). “N/A” denotes species lacking discrete caging events. Species marked with (*) were excluded from waiting-time model fitting due to an insufficient number of events. Std, standard deviation. See **Supplementary Table 1** for tail sizes and ΔAIC values, and for 95% confidence intervals of the other transport statistics.

| **Transport mode** | **Particle** | **Mean Diameter ± std (nm)** | **Ensemble α** | **Median D<sub>app</sub> (μm<sup>2</sup>/s)** | **Kurtosis τ = 0.05 s** | **Kurtosis τ = 0.25 s** | **Caging Behavior** | **Escape *τ<sub>c</sub>* (s)** |
|---|---|---|---|---|---|---|---|---|
| Sterically dominated | *Agathobacter rectalis* | 133 ± 36 | 0.97 | 1.05 | 3.28 | 3.38 | Absent | N/A |
|  | *Anaerostipes caccae* | 183 ± 54 | 0.92 | 0.70 | 3.45 | 3.49 | Absent | N/A |
|  | Astrovirus | 226 ± 120 | 0.94 | 0.66 | 3.51 | 3.42 | Absent | N/A |
|  | *Bacteroides fragilis* | 172 ± 61 | 0.95 | 0.77 | 3.27 | 3.13 | Absent | N/A |
|  | *Bacteroides ovatus* | 147 ± 65 | 0.93 | 1.01 | 3.48 | 3.48 | Absent | N/A |
|  | *Roseburia amylophila* | 159 ± 47 | 0.94 | 0.94 | 3.68 | 3.77 | Absent | N/A |
| Weak, non-specific interactions | *Bacteroides thetaiotaomicron* | 194 ± 91 | 0.94 | 0.82 | 4.01 | 3.67 | Frequent | * |
|  | *Bifidobacterium longum subsp. infantis* | 123 ± 56 | 0.90 | 0.70 | 5.29 | 4.38 | Frequent | 0.35 |
|  | *Faecalibacterium duncaniae* | 148 ± 63 | 0.93 | 0.78 | 4.46 | 3.86 | Frequent | 0.36 |
|  | *Fusobacterium nucleatum* | 212 ± 109 | 0.89 | 0.46 | 5.62 | 4.04 | Frequent | 0.39 |
|  | Norovirus | 196 ± 88 | 0.93 | 0.73 | 5.08 | 4.13 | Frequent | 0.32 |
|  | Rotavirus | 129 ± 83 | 0.95 | 1.31 | 4.49 | 3.89 | Frequent | * |
|  | *Streptococcus mutans* | 117 ± 50 | 0.93 | 1.22 | 4.33 | 3.50 | Frequent | * |
| Strong Interactions | *Enterococcus faecalis* | 150 ± 59 | 0.92 | 0.61 | 5.11 | 4.69 | Persistent | Power Law |
|  | *Phocaeicola vulgatus* | 174 ± 67 | 0.93 | 0.82 | 4.20 | 3.76 | Persistent | Power Law |
|  | SARS-CoV-2 | 156 ± 62 | 0.87 | 0.27 | 4.02 | 3.90 | Persistent | Power Law |

Consistent with these kurtosis profiles, trajectory segmentation classified biological particles into three broad behavioral classes (**Table 1**). Unlike the population-level GMM applied earlier, which classified whole trajectories as slow- or fast-moving based on bulk D_app_, trajectory segmentation analyzes step-displacement distributions within individual trajectories to resolve the fine-scale dynamics of particle motion. Species near the PEGylated baseline exhibited few trapping events, consistent with steric-dominated navigation without persistent entrapment. The remaining species displayed characteristic “stop-and-go” transport: alternating between “caged” periods of biochemical tethering to mucus fibers, quantified as cage waiting times, and “hops”, defined as rapid, unhindered displacements across fluid-filled pores to adjacent regions and quantified as jump lengths (**Figure 3C**).

Analysis of cage waiting times revealed clear kinetic differences between the stop-and-go species (**Figure 3D**). Weakly interacting particles, such as *F. nucleatum* and *B. infantis* bEVs, exhibited survival curves with a sharp downward plunge. Their cage waiting times were better described by exponential distributions (Akaike information criterion difference (ΔAIC), exponential minus power-law, between −3.2 and 0.8, favoring or indistinguishable from exponential; mean escape time *τ_c_* = 0.36 s), consistent with weak, non-specific interactions readily overcome by thermal fluctuations (**Supplementary Figure 3A**). Rotavirus, *B. theta*, and *S. mutans* bEVs showed intermittent motion but too few caging events for survival analysis, which may reflect highly transient trapping below the temporal resolution of our segmentation algorithm. Strongly interacting particles, including SARS-CoV-2 and (more tentatively) *P. vulgatus* and *E. faecalis* EVs, displayed survival curves with an extended linear stretch, indicative of a broad distribution of trapping times (**Figure 3D**). These distributions favored a power law, strongly for SARS-CoV-2 and only modestly for the two bEVs (ΔAIC=54.1 for SARS-CoV-2, ΔAIC=2.9 for *P. vulgatus,* and ΔAIC=2.8 for *E. faecalis*; **Supplementary Figure 3B**), indicating that while many of those particles detach quickly, some remain stuck for much longer rather than escaping on a predictable timescale.

Because mucins are negatively charged, we asked whether bEV surface charge could explain species-specific trapping, as greater negative charge would be expected to reduce retention through electrostatic repulsion^10^. In 10 mM NaCl, *B. ovatus* (sterically dominated transport) and *P. vulgatus* EVs (power-law trapping) were similarly and moderately negatively charged (*B. ovatus* −13.3 ± 0.6 mV, *P. vulgatus* −14.4 ± 0.8 mV; **Supplementary Figure 4**). SYBR Gold labeling shifted the zeta potential of *B. ovatus* EVs by only about −1.1 mV. The difference in trapping behavior between these bEVs was therefore not accompanied by a comparable difference in net surface charge, suggesting that features beyond net charge contribute.

Despite these dramatic differences in waiting times, jump-length distributions were remarkably similar. Most species exhibited peak jump lengths between 0.2 and 0.4 µm, consistent with a characteristic structural length scale in HCDM of approximately 300 nm. Occasional longer jumps (> 1 µm) indicate the presence of larger pores or defects within HCDM (**Figure 3E**).

To determine whether the spike protein contributes to the trapping in SARS-CoV-2, we generated spike-less virions using a neutrophil serine protease cocktail^18^. Coronaviruses bind sialic acid on cell-surface mucins via their spike protein, a known mechanism for adhesion and entry^19,20^. Spike removal resulted in a massive 3.82-fold increase in median mobility (D_app_) relative to intact wild-type (WT) virions (**Figure 3F**). Spike removal also shifted the ensemble α toward free diffusion (0.97 vs. 0.87 for WT). Since spike is known to bind terminal sialic acids, which are common in mucus, we next examined whether competitive inhibition with exogenously added free sialic acid (Sia) would increase SARS-CoV-2 diffusion rates. Pre-treatment of the WT virions with Sia increased the D_app_ in a dose-dependent manner, yielding a 1.4-fold at 100 µM, and a 2.75-fold increase at 1 mM (**Figure 3F**). These shifts suggest that the spike-sialic acid interaction contributes substantially to SARS-CoV-2 trapping.

Together, these results suggest that while the mucus mesh sets a common structural length scale, it is the species-specific surface properties, dictating the duration and strength of local tethering, that ultimately shape a biological particle’s ability to move through mucus.

## DISCUSSION

For over a decade, the two-layer model has dominated our understanding of colonic mucus, postulating a sharp demarcation between a firmly adherent inner layer and a loose, bacteria-colonized outer layer^2,3,5^. This framework has provided an important basis for understanding bacterial exclusion. We examined whether this framework extends to nanoscale particles, using freshly collected *ex vivo* colonic mucus. Our results indicate that, at the 100 nm scale, colonic mucus is not depth stratified. Instead, slower- and faster-moving particles coexist throughout the mucus thickness, with no consistent mobility trend. Both populations also persisted after removal of the superficial mucus, becoming more clearly separated.

While the biochemical origin of the slow-moving population remains to be defined, we hypothesize that it may arise from heterogeneous expansion of newly secreted mucus granules (**Figure 4**). Goblet cells secrete mucus as condensed, Ca^2+^- and pH-stabilized granules that expand upon release, a process previously implicated in forming the inner mucus layer^21^. If this expansion is heterogeneous, partially unfolded granule material could persist as tightly meshed regions among more expanded, less crowded ones. This model could also explain why shaving, which increased mobility in one of the two animals, did so mainly in the fast population: once the superficial mucus is removed, particles may enter newly expanded, less crowded regions.

**Figure 4.**
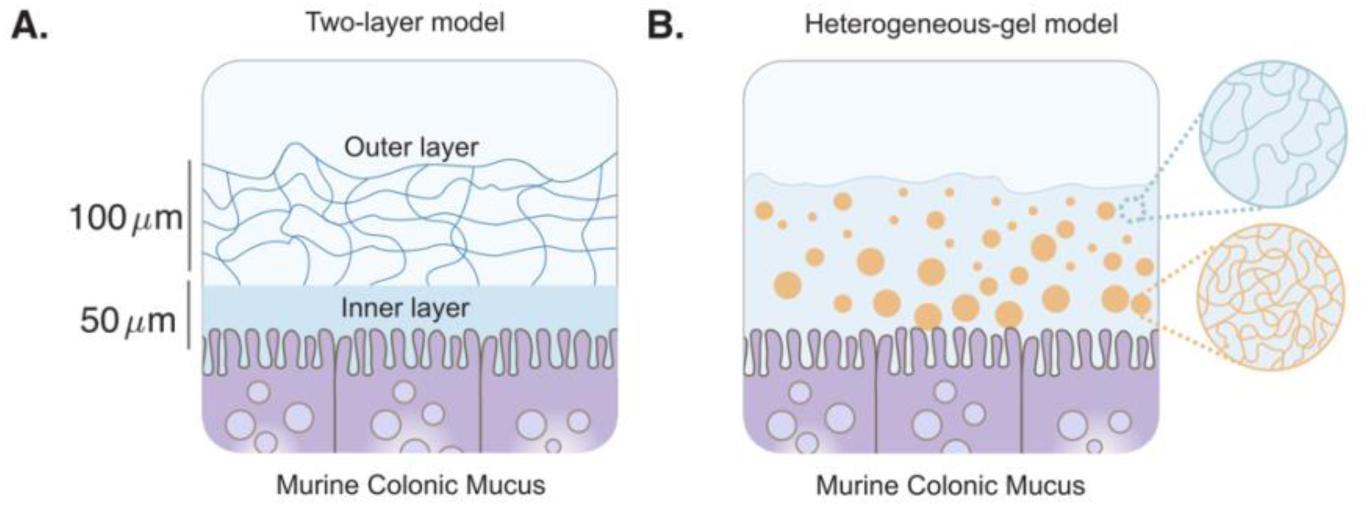
**(A) The classic two-layer model**. The classical paradigm describes colonic mucus as a loose outer layer and a firmly adherent inner layer, with this architecture contributing to bacterial exclusion at the micron scale. **(B) The heterogeneous-gel model.** Proposed structural model for murine colonic mucus, in which denser regions (yellow) are interspersed with looser regions along the lumen-to-epithelium axis. At every depth, 100 nm particles encounter regions of differing mobility. Most particles diffuse relatively freely, while a smaller fraction moves 1.3-fold more slowly in superficial mucus and 2.05-fold more slowly in shaved mucus. Larger (200 nm) particles are almost entirely excluded from the bulk gel.

A slower population was also present in ileal mucus. However, ileal mucus was 1.4- to 1.7-fold more permeable than colonic mucus and showed more consistent mobility across stacks and animals, whereas colonic mucus exhibited greater animal-to-animal variability. Because the colon, unlike the ileum, sustains steady mucus growth *ex vivo*^22^, differences between animals in the rate and extent of secretion and expansion could produce this variability. The rare, very slow particles in the ileum, found only in deep planes, are consistent with prior studies of *ex vivo* porcine jejunal mucus showing spatial heterogeneity in particle trapping despite similar local microrheological properties within diffusive regions.^23^

To extend our findings from the native tissue into a tractable platform for high-throughput studies, we evaluated human cell-derived mucus (HCDM). HCDM offers a standardized, physiologically relevant alternative^17^ to synthetic hydrogels, which often fail to reproduce specific non-Newtonian features^24^, or *ex vivo* tissue, which suffer from high variability and rapid degradation^25^. We found that HCDM successfully reproduces key microscale transport signatures of native murine mucus, notably near-Brownian motion and lack of depth stratification. Although HCDM does not reproduce the absolute mobility of mouse mucus, its mechanical consistency^17^ provides a distinct mechanistic advantage. By removing between-animal variation as a confounding variable, HCDM yields a stable rheological background to strictly isolate the effects of nanoparticle surface chemistry on mobility. Consequently, HCDM captures the core particle–gel interaction physics within a simplified framework, making it a tractable tool for targeted, high-throughput assays.

Leveraging this standardized HCDM platform, we tracked a panel of four viruses and twelve bEVs to deconstruct the selectivity of the mucosal barrier. Rather than strictly segregating by physical size, biological nanoparticles exhibit highly diverse transport behaviors. Some bEVs navigated the network with minimal resistance, similar to the behavior of PEGylated nanoparticles. Conversely, a large fraction of biological nanoparticles experienced transient caging consistent with weak, non-specific interactions, escaping through predictable, thermally driven random processes. At the absolute extreme of this spectrum, SARS-CoV-2 and, more tentatively, *P. vulgatus* and *E. faecalis* EVs, faced a landscape of high-affinity chemical traps that may arise from multivalent binding, such as spike-mucus interactions. These particles undergo persistent caging characterized by heavy-tailed, power-law residence times. Crucially, while the duration of confinement diverges dramatically across these interactions, the spatial distance of their discrete jumps was largely conserved. Jump-length distributions peaked between 0.2 and 0.4 µm. This indicates that whether a particle is delayed by weak interactions or strong multivalent adhesion, its ultimate spatial displacement is constrained by the same physical pore network.

These findings also have implications for host-microbiome communication, as bEVs can deliver microbial signals to host epithelial and immune cells^26^. Across our panel of twelve bEV populations from Gram-positive and Gram-negative bacteria, differences in mobility suggest that vesicle surface characteristics may influence their fate within mucus. This interpretation is consistent with studies of synthetic nanoparticles showing that properties such as hydrophilicity and charge affect mucus penetration and retention^11,27,28^. Because mucins carry a net negative charge, negatively charged particles are generally expected to experience weaker electrostatic interactions with mucins, favoring mucus penetration, whereas positively charged particles may exhibit greater adhesion and retention^10^. However, in the bEVs we characterized, the more strongly trapped population was not less negatively charged, so net surface charge alone does not explain the differences in trapping, suggesting that features beyond overall charge, such as surface protein or glycan composition, may contribute. Our SARS-CoV-2 experiments provide complementary evidence that surface components can influence mucus interactions: proteolytic cleavage of the spike protein increased mobility about four-fold, and competitive inhibition with free sialic acid increased it in a dose-dependent manner. Thus, particle-mucus interactions may influence host-microbiome communication by regulating not only which microbial signals are present, but also their access to the epithelial surface.

In sum, our findings reveal marked nanoscale heterogeneity in colonic mucus that is directly relevant to the transport of submicron particles, including viruses and bEVs. Rather than behaving solely as a stratified bilayer that excludes bacteria, colonic mucus supports slower- and faster-moving particles at every depth, with permeability that varies primarily between animals. In a standardized human cell-derived mucus model, we further found that biological nanoparticles exhibit distinct transport behaviors that depend on their interactions with the mucus network, ranging from minimal resistance to transient confinement and persistent trapping. Together, these results provide a physical framework for understanding how the mucus barrier regulates the movement of viruses and bEVs, offering new insight into the mechanisms that shape host-microbiome interactions at the mucosal interface.

## METHODS

### Mouse handling and tissue collection

All animal procedures were approved by the Cornell University Institutional Animal Care and Use Committee (IACUC; Protocol no. 2016-0088). Fresh intestinal mucus was collected from healthy 9-week-old mice to examine depth-dependent particle transport. Mice included three female C57BL/6J mice obtained from The Jackson Laboratory (strain no. 000664), and two male APP/PS1 negative littermates on a C57BL/6J background, kindly provided by Dr. Chris Schaffer. Female C57BL/6J mice were acclimatized for 1 week upon arrival, co-housed, and maintained on alfalfa-free imaging chow (LabDiet, 5V5R), with standard drinking water available ad libitum. Male APP/PS1 negative mice were maintained in standard laboratory chow (Teklad LM-485, Envigo) with standard drinking water available ad libitum. At 9 weeks of age, mice were euthanized by CO_2_ asphyxiation followed by cervical dislocation. Ileal and colonic tissues were isolated, opened longitudinally, and gently submerged in 50 mL Dulbecco’s phosphate-buffered saline (DPBS) to remove luminal contents while preserving the native mucus layer. The intestinal tract was excised from the proximal duodenum to the distal colon. This preparation follows earlier *ex vivo* particle-tracking studies of mucus on freshly excised tissue^29^. Tissues were placed in 6-well plates containing DPBS, kept on ice, and used immediately. Fluorescent polyethylene glycol coated polystyrene nanoparticles of 100 and 200 nm in diameter were prepared as previously described by Zhao et al.^30^, dropped to the luminal surface, and incubated for 5 - 10 min at room temperature. Excess nanoparticles were removed by gentle rinsing with DPBS. For imaging, tissues were mounted luminal side down in a 23 mm diameter FluoroDish (World Precision Instruments, Sarasota, FL) in DPBS and imaged in an Elyra PS.1 PALM/SIM microscope (Zeiss, Germany) at room temperature. This mechanically stable *ex vivo* preparation was used to minimize tissue motion and bulk fluid flow during single-particle tracking, allowing nanoparticle displacements to be attributed primarily to interactions with the mucus network. Room-temperature imaging was selected to maintain a stable preparation during the measurements. In our previous work, we found no significant differences in the mechanical properties of mucus between room temperature and 37°C^17^. To access the firmly, adherent mucus, both colons and ileums were gently shaved with a glass slide. To examine mucus thickness, same tissue resections were stained NucBlue Live (Thermo Fisher) and imaged at 63x using a Zeiss LSM880 confocal multiphoton microscope (Zeiss, Germany).

### Human cell-derived mucus (HCDM)

HT-29-MTX-E12 cells were cultured in Dulbecco’s Modified Eagle Medium (DMEM) supplemented with 10% fetal bovine serum (FBS) at 37 °C in a humidified incubator with 5% CO_2_. For all experiments, cells were seeded onto 22 mm circular coverslips (Thermo Fisher Scientific, Waltham, MA) placed in 6-well plates (Corning) and maintained for 21 days to allow the development of a mature mucus layer.

### Viral particles

Human astrovirus (VR-1936), murine norovirus 1 (VR-1937), and rotavirus A (VR-2018) were purchased from the American Type Culture Collection (ATCC). A lentiviral pseudotyped SARS-CoV-2 was obtained from VWR (cat# 76515-508). All viral stocks were prepared by diluting the as-received vials 1:4 in DPBS and stored at −80 °C until use.

### Media Preparation and Bacterial Strains

Media used in this study included yeast casitone fatty acids (YCFA) supplemented with 0.5% glucose, brain heart infusion supplemented (BHIS) broth, and bifidobacterium broth. The pH of all media was adjusted to 6.8–7.0. The following bacterial strains were used: *Bacteroides fragilis* ATCC 25285, *Bacteroides ovatus* ATCC 8483, *Phocaeicola vulgatus* ATCC 8482, *Fusobacterium nucleatum* ATCC 25586, and *Bifidobacterium longum subsp. infantis* ATCC 15697; *Bacteroides thetaiotaomicron* DSM 2079, *Faecalibacterium duncaniae* (formerly *Faecalibacterium prausnitzii*) DSM 17677, *Roseburia amylophila* DSM 102150, *Agathobacter rectalis* DSM 17629, *Anaerostipes caccae* DSM 14662, *Streptococcus mutans* DSM 20523, and *Enterococcus faecalis* DSM 20478 (equivalent to ATCC 19433) were obtained from the DSMZ-German Collection of Microorganisms and Cell Cultures. *B. fragilis, B. thetaiotaomicron*, *A. caccae*, *B. ovatus, P. vulgatus*, *F. nucleatum, S. mutans,* and *E. faecalis* were routinely cultured anaerobically at 37 °C in BHIS broth. *A. caccae, A. rectalis*, *F. duncaniae*, and *R. amylophila* were cultured under identical conditions in YCFA broth. *B. infantis* was cultured anaerobically in bifidobacterium broth. All strains were revived from frozen stocks stored at −80 °C, inoculated into 10 mL of their respective media, and incubated overnight anaerobically. Cultures were then expanded into 150 mL of fresh broth and incubated anaerobically for 24 hours for bEV collection.

### Bacterial extracellular vesicle isolation

Bacterial extracellular vesicles were isolated from 150 mL bacterial broth cultures grown for 24 hours to an OD_600_ of 0.8–1.0. Cultures were centrifuged at 5,000 × g for 30 min at 4 °C to pellet cells. Supernatants were filtered through 0.45 µm filter cups (VWR, Cat. #10040-470) to remove residual cells and debris, then ultracentrifuged at 141,000 × g overnight at 4 °C (Type 45 Ti rotor, Beckman Coulter). The resulting pellets were resuspended in 4 mL PBS and subjected to a second ultracentrifugation at 141,000 × g for 4 hours (TLA 100.4 rotor, Beckman Coulter). Final bEV pellets were resuspended in 500 µL PBS and stored at −80 °C. In some cases, further bEV purification was performed. To this end, bEVs were subjected to OptiPrep™ (iodixanol) density gradient ultracentrifugation. Solutions B and C were prepared by dissolving 0.85 g NaCl in 100 mL of 100 mM HEPES, adjusted to pH 7.4. A 50% iodixanol stock was prepared by mixing OptiPrep (60% iodixanol, Sigma-Aldrich) with Solution B at a 5:1 ratio. Discontinuous gradients were formed by diluting the stock with Solution C to final concentrations of 45%, 40%, 35%, 30%, and 25% (2 mL each), 20% (1 mL), and 15% (0.5 mL), layered sequentially (total 11.5 mL). Gradients were centrifuged at 100,000 × g for 16 hours at 4 °C (SW 41 Ti rotor, Beckman Coulter). Fractions were collected and analyzed for protein content via BCA assay. Residual iodixanol was removed using ultracentrifugation or 10 kDa MWCO centrifugal filters with multiple PBS washes. We did not observe differences in transport properties between bEVs purified by ultracentrifugation alone and those further purified by OptiPrep gradients. Vesicles produced by previously uncharacterized bacterial species (i.e., *A. caccae, A. rectalis, and R. amylophila*) were verified by transmission electron microscopy (**Supplementary Figure 5**).

### Negative Staining and Transmission Electron Microscopy

Samples were prepared for transmission electron microscopy (TEM) using a negative staining protocol. Formvar and carbon-coated 400-mesh copper grids (Electron Microscopy Sciences) were glow-discharged immediately prior to sample application. A 3–5 μL aliquot of the vesicle sample was applied to the grid and allowed to adsorb for 1 minute. Excess liquid was carefully wicked away using #1 Whatman filter paper by touching the edge of the grid to draw off the solution via capillary action. Grids were then immediately placed, sample-side down, onto a 50 μL drop of 1.5% aqueous uranyl acetate positioned on a sheet of Parafilm. After 1 minute of staining, excess uranyl acetate was removed by wicking, and grids were left to air-dry for 5 minutes. Samples were imaged on a JEM-1400 transmission electron microscope (JEOL USA, Peabody, MA) operating at 100 kV. Images were captured using a Veleta 2K × 2K CCD camera (EM-SIS, Germany).

### Particle size determination

The size distribution and concentration of the viral particles and vesicles were determined using a NanoSight NS300 instrument (Malvern Panalytical). Samples were diluted 1:100 in sterile-filtered PBS to achieve a particle concentration within the optimal range (1 × 10⁸–1 × 10⁹ particles/mL). Each measurement consisted of 30 frames per second. Data were analyzed using NanoSight NTA software with automatic settings for blur, minimum track length, and particle size range. Mean diameters were reported from three bEV biological triplicates.

### Biological nanoparticle labeling and sample preparation

Viral particles and bEVs were stained with SYBR-Gold. Excess dye was removed by centrifugation using a 100 kDa MWCO centrifugal unit. Particles were resuspended in PBS and filtered through a 0.45 μm membrane. Goblet cells with a mature mucus layer were rinsed three times with PBS, then incubated with the labeled particles (50–100 μL/mL in PBS) for 10 minutes to allow equilibration. After incubation, monolayers were rinsed with PBS to remove excess particles. The coverslip was then removed and inverted onto a 23 mm diameter FluoroDish for imaging.

### Single-particle tracking (SPT)

Depth-resolved SPT was performed on an Elyra PS.1 PALM/SIM microscope (Zeiss, Germany) equipped with a 63×/1.4 oil immersion objective (190 μm working distance) and a pco-edge sCMOS TV2 camera. For each imaging field, a 500-frame time series was captured at 0.05 s intervals (25 s) at sequential focal planes. For native murine tissue, Z-stacks were collected at 10-20 μm steps from the luminal surface to a maximum depth of 130 μm at the same lateral position. For transport studies of biological nanoparticles in HCDM monolayers, imaging was performed at multiple locations and across at least three biological replicates. Particle trajectories were detected and linked using TrackMate plugin in ImageJ, and the resulting .xml files were imported into MATLAB (R2023a, MathWorks) for custom analysis.

### Data pre-processing and mean squared displacement (MSD) fitting

To ensure statistical validity for MSD analysis and hopping detection, trajectories were filtered to exclude tracks shorter than 15 frames. Time steps were scaled to the experimental frame interval (0.05 s). To prevent bulk fluid flow from inflating diffusion coefficients, we applied a per-file drift correction. All depth analysis uses the per-image depth recorded at acquisition. A file was corrected when its mean frame-to-frame velocity exceeded 0.05 μm/s and differed from zero by more than three standard errors on at least one axis, by subtracting the global drift vector from all trajectories of that file. The ensemble MSD was fitted to the anomalous diffusion model:

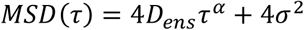

where *D_ens_* is the ensemble generalized diffusion coefficient, α is the anomalous exponent, and σ is the static localization error offset. In the fit, τ^α^ was replaced by its average over the 50 ms exposure (motion blur) and α was bounded above by 1. The anomalous exponent α of a group of tracks (a depth bin, a stack, an animal, a medium or a particle species) was estimated from the ensemble MSD at 1-10 frames with 95% intervals from 500 bootstrap resamples of stacks. Mobility was quantified by the apparent diffusion coefficient D_app_, calculated for each track from its time-averaged MSD at the single lag τ_0_ = 0.25 s and corrected for localization error and exposure blur:

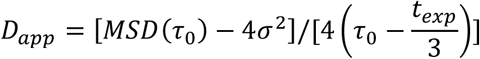

where *t_exp_* = 50 ms is the exposure time. To account for variable fluorescence intensity across specimens, we performed a sensitivity analysis of the fits to σ. Bright PEGylated particles (100 nm) yielded a mean X-Y localization precision of 18.6 nm (root-mean square 19.3 nm, SD 5.1 nm; **Supplementary Figure 6**). Because dimmer biological particles are localized less precisely, we evaluated offsets from σ = 0 to 60 nm. This range produced no significant changes in extracted transport parameters. Consequently, σ was fixed at the measured root-mean-square precision of 19.3 nm for the PEGylated particles in mucus and an upper-bound 24.5 nm (60 nm 95% localization radius) for the bEVs and viruses.

### Optical and tracking validation

To confirm that imaging quality was maintained deep in the tissue, we evaluated three key tracking metrics as a function of z-depth: (1) detection, (2) tracking stability, and (3) anisotropy. For detection, trajectory density was monitored to ensure uniform particle detection throughout the bulk of the mucus layer. For tracking stability, we verified that the mean duration remained flat or improved with depth, ruling out the fragmentation of trajectories due to reduced signal-to-noise ratios in deeper planes. For anisotropy, we calculated the aspect ratio by determining the ratio of the eigenvalues of the radius of gyration tensor for each track. The non-monotonic depth profiles of anisotropy were used to validate that deep structural features were biological in origin and not an artifact of spherical aberration (**Supplementary Figure 7**).

### Mixed-effects modeling for murine spatial dynamics

Depth trends were analyzed while accounting for the hierarchical nature of the data (5,138 trajectories for colon, 1,424 trajectories for ileum, nested within 5 mice (colon) and 2 mice (ileum) containing multiple stacks). The models included depth as a fixed effect and Mouse ID as a random effect, with log10 D_app_ as the response, thereby preventing pseudoreplication bias where a single mouse with high data density could disproportionately influence the global slope. Variance partitioning was performed to quantify the relative contributions of particle-to-particle heterogeneity, biological mouse-to-mouse variation, and technical inter-stack variability after removing the variance expected from estimation noise at each track length (see the mixture model below). To test for monotonic depth-dependent changes in domain abundance and mobility, we performed Spearman’s rank correlation. For each region and condition, trajectories were grouped into overlapping depth bins (20 µm width, 10 µm step). Within each bin, we calculated the fraction of slow and fast trajectories and the median D_app_ for each population. Spearman’s ρ was computed between bin depth and each metric; p < 0.05 indicated a significant monotonic trend. In addition, the slow share of each image (stack × depth, the mean Pslow of its tracks) was correlated with depth within stacks, with p from permuting depths within each stack (20,000 permutations).

### Comparison of HCDM with murine tissue

To rigorously compare the baseline transport signatures of HCDM against native murine tissue, log10 D_app_ was compared between HCDM (1,047 trajectories), colon (5,138) and ileum (1,424) with Mann–Whitney U tests (Bonferroni correction for three comparisons) and the effect sizes Cliff’s δ and Cohen’s d. Because tracks from one animal or one imaging plane are not independent, these p-values are descriptive, and the comparison rests on animal-level medians: the median log10 D_app_ of each mouse (5 colon, 2 ileum) was compared with the HCDM median. To evaluate the macroscopic spatial uniformity of the HCDM matrix, the median D_app_ of each of the 11 imaging planes (0–100 µm, 10 µm spacing) was correlated with depth (Spearman’s ρ; descriptive). Spatial trends among the discrete mobility subpopulations within HCDM were further evaluated using the fitted mixture model, in which the slow share was allowed to depend on plane depth (logistic trend; likelihood-ratio statistic, with p from shuffling the plane depths over 1,000 permutations).

### Mixed-effects modeling for biological nanoparticles

To analyze transport across biological nanoparticle species while accounting for hierarchical data structure (11,174 trajectories nested within 16 nanoparticle species), mobility metrics were evaluated using LME models. The D_app_ were log10-transformed to satisfy residual normality assumptions, α was summarized for each species by its ensemble α (the exponent of the pooled MSD of the species’ trajectories, with a bootstrap interval over image files). The LME was fit via maximum likelihood estimation in MATLAB. Particle diameter (continuous), particle class (categorical: virus vs. bEV), and their interaction were included as fixed effects. Nanoparticle species was incorporated as a random intercept in the D_app_ model to account for intrinsic biological heterogeneity and avoid pseudoreplication arising from unequal trajectory counts across species. Statistical significance of fixed effects was assessed using marginal ANOVA F-tests (p < 0.05).

### Gaussian mixture modeling (GMM) with track-length-dependent noise

To determine whether nanoparticle diffusion followed a single population or several, we employed Gaussian Mixture Models (GMM) on log-transformed D_app_, centered on the median of each stack, for each mucus type (colon, ileum, or HCDM). We fit one-, two-, and three-component GMM by maximum likelihood (Nelder–Mead, multiple random starts). The two-component model was compared with the one-component model by the likelihood ratio, whose null distribution came from a parametric bootstrap (1,000 resamples). The three-component model was compared with the two-component model by the same likelihood ratio. Individual trajectories were then characterized by their posterior probability (Pslow) of belonging to the slow population, from a two-component model in which the slow weight depends on log track length. Centering on the stack median removes offsets between stacks and animals, so all stacks of a region were fitted together. In ileum, 28 tracks with D_app_ < 0.1 µm^2^/s (2.0%) were excluded from the fit and analyzed separately. Shaved stacks, and the intact tracks of the same animals (colon, mice 4 and 5), were fitted separately in the same way.

### Non-gaussian dynamics

To characterize the non-Gaussian nature of the diffusive dynamics, we computed the kurtosis of the displacement distributions at specific lag times. From each drift-corrected trajectory, we extracted all overlapping one-dimensional displacements along the x-axis for time lags of *τ* = 0.05, 0.25 and 0.50 s. For a given lag, the kurtosis was calculated as κ(τ) = ⟨(Δ*x*)^4^⟩/⟨(Δ*x*)^2^⟩^2^ (κ = 3 for a Gaussian). To assess the statistical uncertainty, we performed bootstrap resampling (1000 iterations) on the pooled displacement sets, yielding the 95 % confidence intervals for each lag time.

### Trajectory segmentation and parameter extraction

To distinguish localized confinement from discrete translocation, continuous particle trajectories were decomposed into caged and mobile states using a data-driven segmentation algorithm. Frame-to-frame step displacements (Δt = 0.05 s) from all trajectories were pooled and log-transformed to correct for skewness. A two-component Gaussian mixture model (GMM) was fitted to this global distribution to mathematically separate caging from inter-pore translation. The critical spatial displacement threshold (*r*_crit_) was defined objectively as the intersection between these components. If the GMM failed to converge or the secondary mode was indistinguishable from the noise floor (mean step below 1.1 times the 95% localization radius of 60 nm), a conservative fallback threshold based on instrument localization precision (1.5 times that radius, 90 nm) was applied. To refine state identification and eliminate artifacts, strict kinetic and geometric gates were applied. A caged segment was a run of at least 10 consecutive frames (0.5 s) in which the 5-frame moving average of the step size stayed below the larger of 0.8 times the 90th percentile of that track’s smoothed step size and 1.5 times the localization radius (90 nm). To distinguish true diffusion from directional drift, hops were required to cover a net displacement above *r*_crit_ and to exceed a minimum instantaneous velocity of 0.1 µm/s (net displacement divided by hop duration), derived from the 5th percentile of the candidate hop velocities of the slowest species (SARS-CoV-2) and applied to all species, while a 20 µm/s upper limit rejected non-physical camera anomalies. Caged segments were further validated using shape metrics; we applied cutoffs for straightness index (SI < 0.5), aspect ratio (AR > 0.05), and for the radius of gyration (below 3 times the localization radius, 0.18 µm) to eliminate directed transport and 1D tracking artifacts. Events were then categorized by the states at their two ends. Internal hops, transitions connecting two fully resolved confinement states, were used for jump-length statistics. Escapes, occurring when a particle exited the focal plane before resolving a cage, were included in global mobility statistics. Caged segments touching the first or last frame of a track were kept in the waiting-time distributions. Consecutive large displacements without an intermediate cage were categorized separately as transport.

### Statistical modeling of confinement kinetics

The empirical survival probability distributions of the cage waiting times, *p*(τ > *t*), were analyzed for all species. Because heavy-tailed distributions are highly sensitive to finite-size effects and noise at short timescales, we employed maximum likelihood estimation (MLE) combined with the Kolmogorov-Smirnov goodness-of-fit minimization approach (the plfit method^31^) to rigorously identify the optimal lower bound (*x_min_*) for the distribution tail. The extracted tail data (*t* ≥ *x_min_*) were then fitted to two competing continuous time random walk relaxation models: an exponential decay model (exp(−(*t* − *x_min_*)/*τ_c_*)), representing thermally driven escape from viscoelastic crowding, and a power-law model (*p*(*t*) ∝ *t^−β^*), indicative of scale-free, high-affinity biochemical trapping. Here, *p*(*t*) is the probability density of the waiting times and *τ_c_* is the mean waiting time in excess of *x_min_*. Models were compared by the Akaike Information Criterion (AIC), using ΔAIC = AIC_exp_ - AIC_power_. Following established statistical thresholds^32^, ΔAIC > 7 was interpreted as strong support for the power-law model, 2 to 7 as modest support, −2 to 2 as indistinguishable models, and ΔAIC < −2 as support for the exponential.

### SARS-CoV-2 spike protein removal using neutrophil proteases

SARS-CoV-2 particles (approx. 5 × 10^6^ particles/mL in PBS) were treated with human neutrophil proteases known to cleave the spike protein^18^: cathepsin G (CatG; from human sputum, Elastin Products Company), neutrophil elastase (NE; EMD Millipore), and proteinase 3 (PR3; from neutrophils, Athens Research & Technology). Enzymes were reconstituted in DPBS and added at final concentrations of 200 nM (CatG and PR3) and 5 µg/mL (NE). Viral suspensions were incubated at 37 °C for 4 h with gentle agitation. Reactions were terminated by adding a protease inhibitor cocktail (Sigma-Aldrich, cat. #45-P1860-1ML), followed by cooling on ice. Treated viral particles were purified using Amicon® Ultra centrifugal filter units (100 kDa MWCO) at 20,000 × g for 15 min three times. The purified viruses were resuspended in PBS and stored at −80 °C. Size and concentration of SARS-CoV-2 post-treatment were assessed with a NanoSight NS300 instrument.

## Zeta potential measurement

Zeta potential of bEVs from *B. ovatus* and *P. vulgatus* was measured by electrophoretic light scattering on a Zetasizer Nano ZS (Malvern Panalytical, UK) using disposable folded capillary cells (DTS1070). bEV suspensions (20, 25, or 80 µL) were diluted to 1 mL final volume in 0.22 µm-filtered 10 mM NaCl and equilibrated at 25 °C for 120 s before measurement in three consecutive runs. Electrophoretic mobility was converted to zeta potential using the Smoluchowski approximation (**Supplementary Figure 4**). To test whether nucleic acid labeling alters surface charge, a subset of *B. ovatus* bEVs was stained with SYBR Gold (5 µL per mL, protected from light; free dye was removed using a 100 kDa MWCO centrifugal unit) and measured under identical conditions.

## Data availability

Custom MATLAB scripts and trajectory files (.xml) are publicly available on GitHub (repository link: https://github.com/ariassu28-arch/intestinal-mucus-particle-tracking).

## Acknowledgements

We thank Jiatong Mei for assistance with single-particle trajectory analysis and John Grazul for expert support with sample preparation and transmission electron microscopy.

