## Supplementary Information for "Colonic mucus architecture and particle-specific interactions shape the transport of viruses and bacterial extracellular vesicles"

*Corresponding author: ibrito@cornell.edu


**Contents: Supplementary Figures 1 to 7**

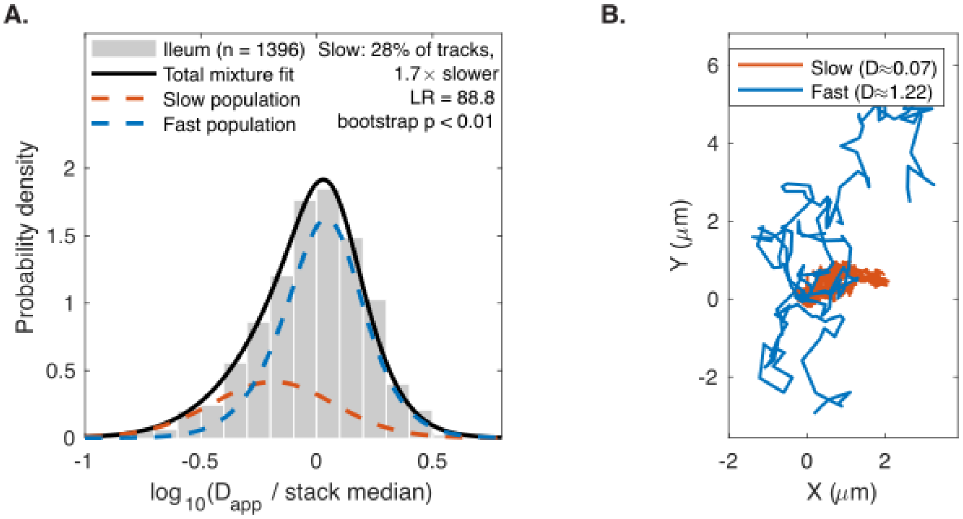


**Supplementary Figure 1. (A)** Gaussian Mixture Modeling (GMM) decomposition of the distribution of log10 $D_{app}$, centered on each stack’s median, in ileal mucus (1,396 trajectories; the 28 very slow tracks are excluded), showing a slower population (28% of trajectories, about 1.7-fold slower than the fast population; likelihood ratio 90.0, parametric bootstrap $p < 0.001$). **(B)** Representative trajectories of a very slow particle (orange, $D \approx 0.07$ $\mu m^2/s$, below the 0.1 $\mu m^2/s$ cutoff) and a fast particle (blue, $D \approx 1.22$ $\mu m^2/s$).

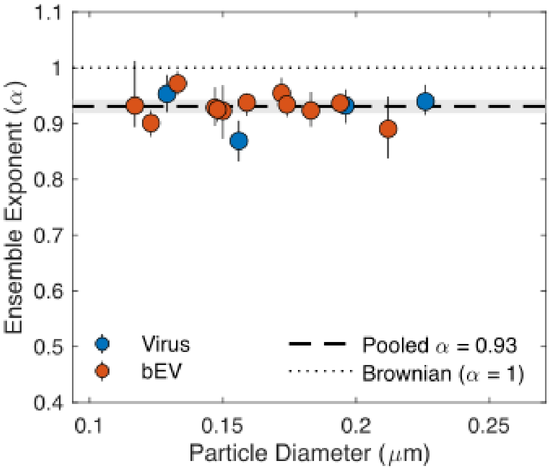


**Supplementary Figure 2. The anomalous diffusion exponent ($\alpha$) of the ensemble MSD of each species plotted against particle diameter.** The horizontal dashed line denotes the pooled exponent ($\alpha = 0.93$, 95% CI 0.92–0.94, shaded) from a random-effects model over the 16 species, and the dotted line marks Brownian motion ($\alpha = 1$). Markers show the ensemble exponent of each species, with vertical bars indicating 95% bootstrap intervals over image files. Colors denote the biological classification of the tracked particles (Blue = Virus, Orange = Bacterial Extracellular Vesicle).

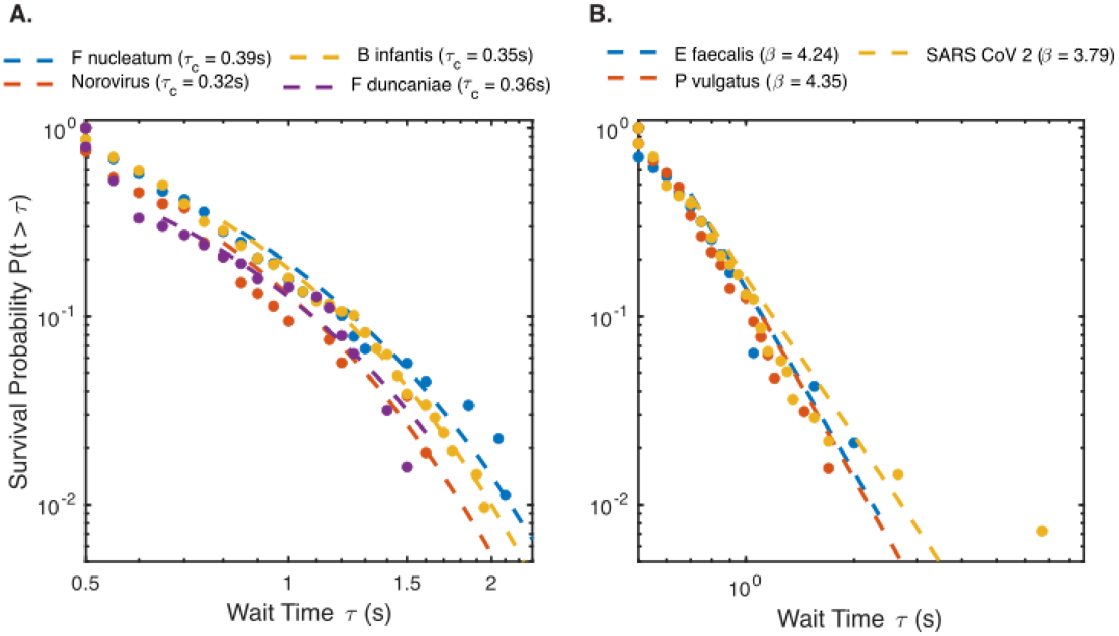


**Supplementary Figure 3. Survival probability distributions of microscopic waiting times reveal distinct trapping kinetics.** Empirical survival probabilities, $p(t > \tau)$, of the cage waiting times between discrete hopping events, plotted on a logarithmic scale. Particle species are separated into two distinct kinetic regimes based on Akaike Information Criterion (AIC) model selection. **(A)** Species exhibiting transient confinement (Norovirus and *F. nucleatum*, *B. infantis, and F. duncaniae EVs*) are better described by a bounded, exponential decay model (dashed lines). The characteristic mean escape times ($\tau_c$) are denoted in the legend. This rapid decay suggests thermally driven escape. **(B)** SARS-CoV-2 and, more tentatively, *P. vulgatus* and *E. faecalis* EVs exhibited a heavy-tailed, power-law distribution (dashed lines). The power law was strongly favored for SARS-CoV-2 (ΔAIC = 54.1, 60 tail events) and more tentatively for *P. vulgatus* (ΔAIC = 2.9, 9 tail events) and *E. faecalis* EVs (ΔAIC = 2.8, 21 tail events). The power-law exponents ($\beta$) are provided in the legend.

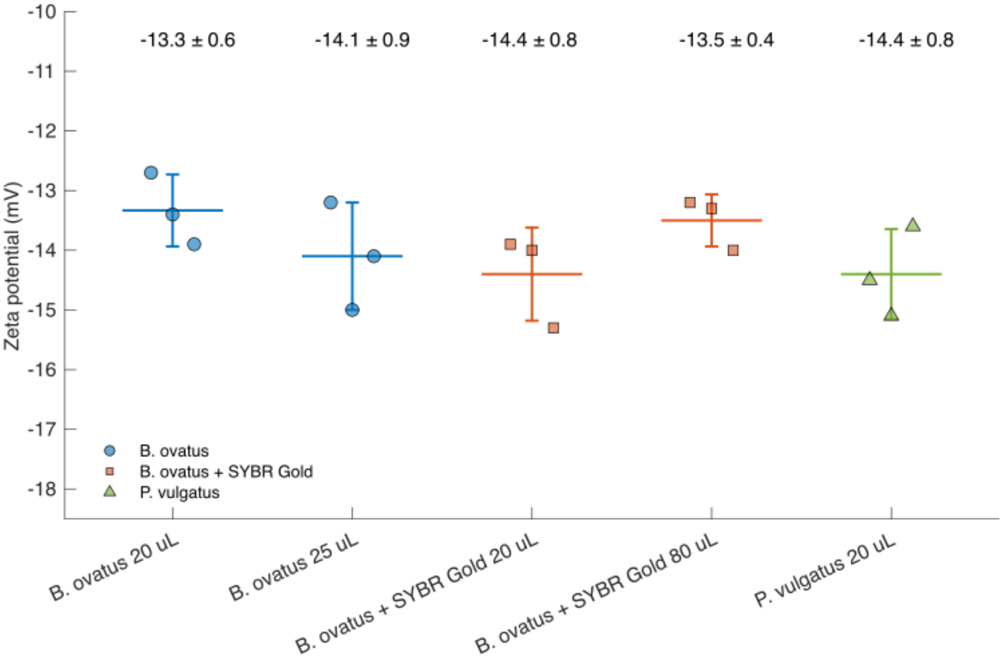


**Supplementary Figure 4. Zeta potential of *B. ovatus* and *P. vulgatus* bEVs and the effect of SYBR Gold labeling.** Zeta potential of *B. ovatus* bEVs (unlabeled, blue circles; SYBR Gold-labeled, orange squares) and *P. vulgatus* bEVs (unlabeled, green triangles), measured in 10 mM NaCl at 25 °C by electrophoretic light scattering (Zetasizer Nano ZS). The x-axis gives the bEV species, labeling state and the volume of bEV suspension added to the measurement (20, 25 or 80 µL in a final volume of 1 mL). Symbols show individual technical replicates (three measurements of one bEV preparation per species), bars show the mean, and whiskers show the SD. Zeta potential was calculated from electrophoretic mobility using the Smoluchowski approximation. Sample conductivity was 1.6–2.9 mS/cm and increased with the volume of bEV suspension added, reflecting ions contributed by the bEV storage buffer.

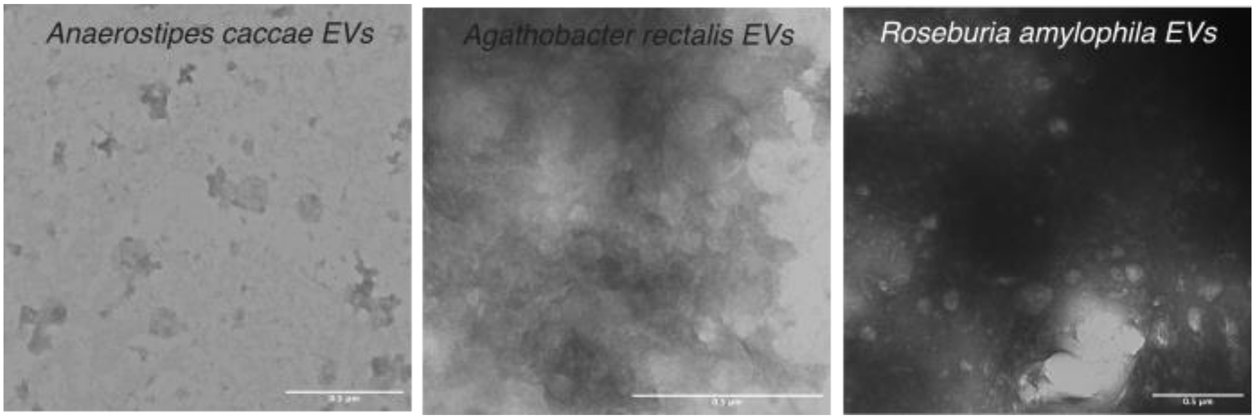


**Supplementary Figure 5.** Transmission electron micrographs of bacterial extracellular vesicles produced by *Anaerostipes caccae*, *Agathobacter rectalis*, and *Roseburia amylophila (*left to right*),* three species whose bEVs have, to our knowledge, not been previously described. Scale bars: 0.5 μm

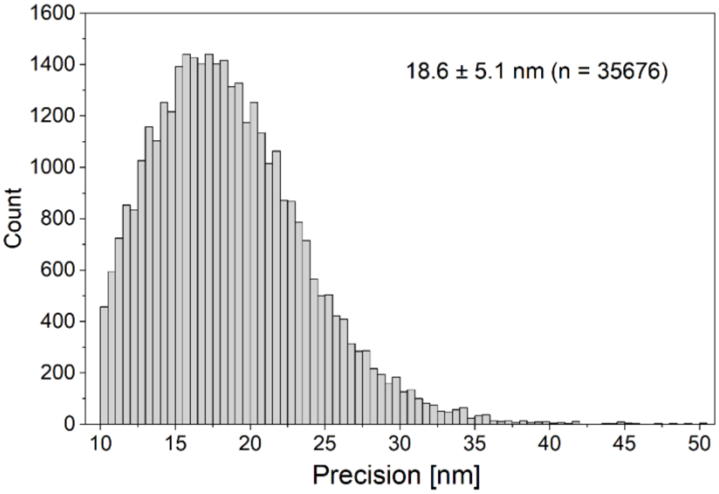


**Supplementary Figure 6.** X–Y localization precision of bright 100 nm PEGylated nanoparticles. The mean localization precision was 18.6 nm (SD 5.1 nm, root-mean-square 19.3 nm; n = 35,676), confirming that localization error was small relative to measured particle displacements.

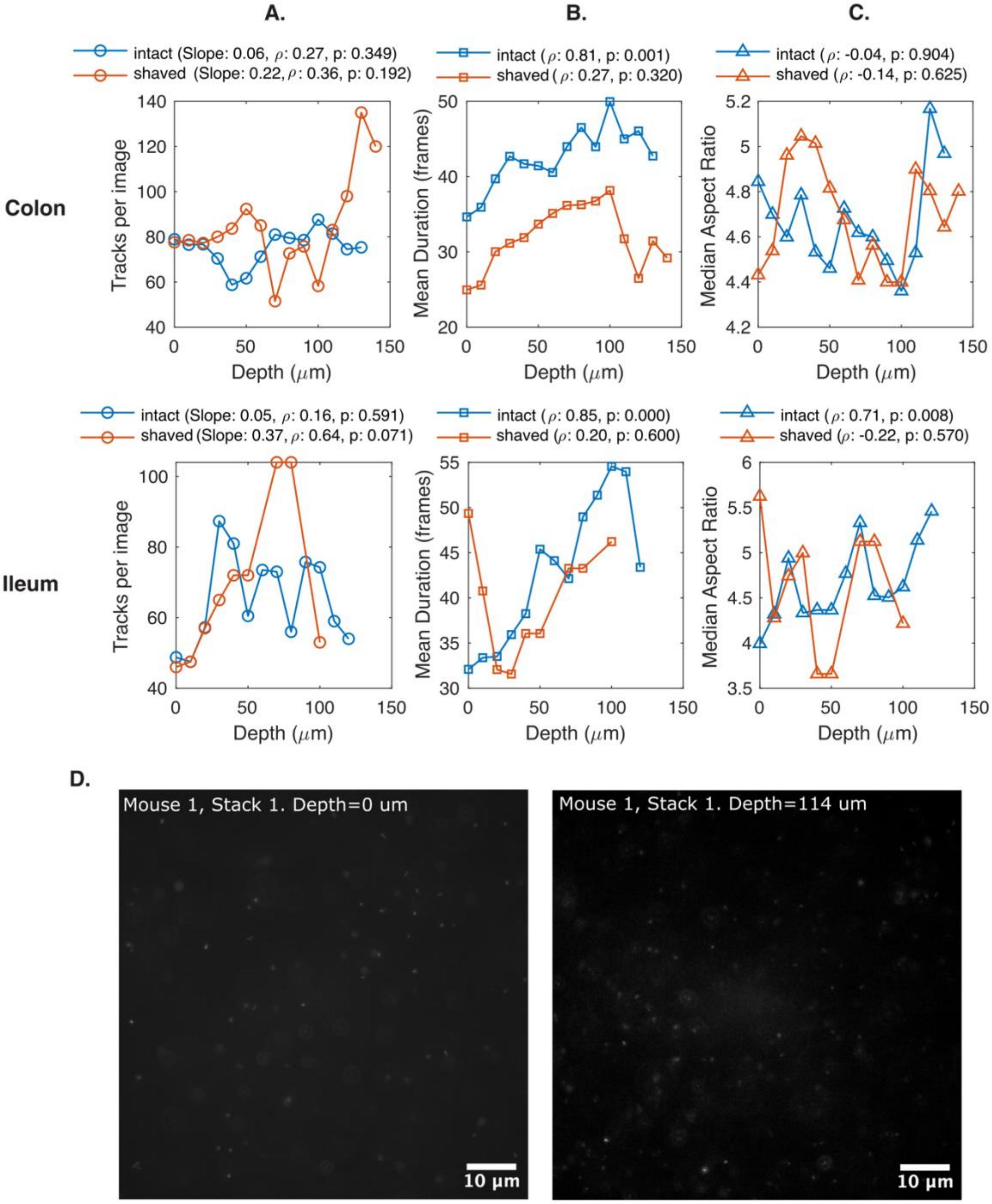


**Supplementary Figure 7. Global depth-dependent tracking quality control for particle imaging in murine colonic and ileal mucus (blue, intact mucus; orange, shaved mucus).** **(A)** Particle count, **(B)** mean track duration, and **(C)** median trajectory aspect ratio as a function of imaging depth. Values in legends indicate Spearman rank correlation coefficients ($\rho$) with associated p-values. **(D)** Representative images of 100 nm PEGylated nanoparticles acquired at the luminal surface (0 μm) and at deep mucus regions (114 μm) from the same imaging stack (mouse 1, stack 1), demonstrating maintained particle detectability at depth despite potential optical aberration.
